# CrowNet 2.0: automated tree canopy monitoring system

**DOI:** 10.64898/2026.12.02.770768

**Authors:** Francesco Chianucci, Mario Giorgioni, Valerio Moretti, Tiziano Sorgi, Maurizio Piovosi, Guido Martini, Andrea Cutini

**Affiliations:** CREA - Research Centre for Forestry and Wood, Arezzo, Italy; CREA - Research Centre for Forestry and Wood, Rome, Italy

**Keywords:** Tree phenology, Leaf area index, Digital cover photography, Canopy cover, Repeated digital photography

## Abstract

Continuous monitoring of tree canopy structure and phenology is central for a wide range of studies. While satellite remote sensing provides repeated information for large spatio-temporal applications, field repeat photography allows collecting information at finer spatial and temporal scales, being suitable for continuous canopy monitoring at tree to stand level. Recent studies pointed out that below-canopy continuous photography can provide a cheap, simple and flexible solution for short- to medium-term monitoring, compared to above-canopy phenocams, avoiding the need of tall towers for installing cameras. An example is the CrowNet system, which is based on repeat daily canopy monitoring using time-lapse camera traps. However, the main limitations of CrowNet and similar below-canopy camera systems are the need to improve the weatherproofing camera system, the automation in screening procedure, and the implementation of an online transmission protocol for remotely-check data acquisition, storage and maintenance, while allowing remote processing of the images.

In this contribution we introduced the CrowNet 2.0 system, which is based on upward-looking webcams. Cameras are protected by a weatherproof hemispherical dome and are continuously power- and internet-supplied. Images are automatically collected at 30’ intervals, stored locally in a local storage, and transmitted, via secure file transfer protocol, to a remote backup storage. Images were thus automatically processed using a batch R routine, which can be programmed through a graphical user interface dashboard, which also allows real-time monitoring, remote control and maintenance of the monitoring system.

We illustrated the use of CrowNet 2.0 in a mountainous beech forest site in Central Apennines, Italy, which has been monitored since July 2025. Raw daily images were quality-checked using three automated procedures, implemented in the R processing routine; this allows to isolate most of the data variability due to poor image acquisition and processing (blurriness, uneven sky or bad weather conditions), resulting in smoother daily time series, from which clear phenological transitions (start and end of season) were inferred by fitting continuous phenological curves. We concluded that CrowNet 2.0 provides a robust, reliable and automated framework for daily canopy monitoring, overcoming most of the previous limitations of below-canopy continuous monitoring methods, which makes this system suitable for operational tree canopy phenology monitoring.

## 1. Introduction

Shifts in the seasonal timing of tree phenological events are amongst the most sensitive biological indicators of climate change (Gusain et al. 2026). Over the last few decades, satellite phenology has provided critical information on how ecosystems respond to such changes, while the establishment of international networks has facilitated collective efforts on large-scale and standardized phenology data collection and sharing (Piao et al. 2019).

While the technological advancements in satellite phenology allows continuous monitoring of vegetation at spatially-extensive temporal and spatial scales, the spatial resolution of remotely-sensed data is often not suited for determining tree to stand scale structural features and phenological events (Sonnentag et al., 2012; Brown et al. 2016). Camera phenological monitoring system (i.e., Phenocam) is a recognized method for complementing satellite studies of vegetation phenology (Sonnentag et al., 2012). This approach uses automated, above-canopy digital cameras to infer phenological transitions from time-series of color or vegetation indices derived from repeat photographs. Phenocams have been widely used for long-term monitoring, supporting evidence on large scale alteration in plant phenology (Brown et al., 2016). However, the time series of color or vegetation indices derived from above-canopy imagery incorporate several features which are not related to actual canopy structure (Brown et al., 2020). In addition, such automated monitoring systems require the installation of cameras on tall towers, typically those associated with carbon flux measurements, which limits their usage in many field research and monitoring sites. Above-canopy cameras mounted on towers may also not effectively capture the phenological signal from the tree canopy layer, particularly in sparser canopies (Ramos et al. 2026).

As an alternative to above-canopy phenocams, recent studies studies pointed out that below-canopy digital repeat cameras can provide a cheaper, simpler and more flexible solution for short term monitoring (Kim et al. 2019; Ramos et al. 2026; Chianucci et al. 2021, 2025). In particular, restricted-view angle approaches like digital cover photography (DCP; Macfarlane et al., 2007) are particularly interesting for repeat canopy retrievals (Ryu et al. 2012, Lang et al. 2017, Toda and Richardson 2018; Chianucci et al. 2021; Kraatz et al. 2025), due to its low cost, simplicity, robustness to varying sky conditions and suitability to most of the camera sensors, including smartphones, camera traps and security webcams (Chianucci 2020). An example of a DCP-based continuous monitoring system is CrowNet (Chianucci et al. 2025), which is based on repeated daily DCP images collected and analysed using time-lapse camera traps. However, three main limitations of CrowNet, and similar below-canopy camera systems, can be summarised as:

I. the need to improve the weatherproofing camera system, to prevent camera failure due to adverse weather (e.g. snow, rain);
II. the automation in quality-check procedures to deal with large time series of images;
III. the implementation of an online transmission protocol for remotely-check data acquisition and storage, while allowing remote processing of the images (Chianucci et al. 2025).

This calls for an improvement of the existing below-canopy solutions towards more robust and automated procedures, along the entire data collection, storage, processing, and transmission workflow.

To address the above limitations, we introduced CrowNet 2.0, which is based on an upward-looking webcam system for continuous digital tree canopy image acquisition. Webcams are continuously power- and internet-supplied, and are programmed to automatically acquire images at 30’ interval; images are both locally stored in a local storage, and transmitted to a remote storage for backup. Images are then processed using a R routine. Two graphic user interfaces (dashboards) allow i) system configuration, control and maintenance; ii) real-time monitoring, quality checking and automated batch image processing. In the next section we illustrated the workflow of the CrowNet 2.0 system, with an example of a time-series acquired in a real beech forest stand.

## 2. Material and Methods

### 2.1 Overview of the CrowNet 2.0 system

CrowNet 2.0 is a below-canopy continuous monitoring system (Figure 1), which is based on repeat DCP image acquisition and processing (Macfarlane et al. 2007). DCP is a restricted view-angle method which provides a detailed, mainly vertical sampling of tree crowns, which allows a fine assessment of canopy cover and related attributes (see example in Figure 4). The system is fully automated and replicated independently for each site; the same workflow is used to manage key tasks, including image acquisition, data storage, data transmission and image processing (Figure 1). Furthermore, it provides real-time remote user access for raw data inspection and checking of processed outputs, along with an automated alert system for monitoring and maintenance purposes.

**Figure 1.**
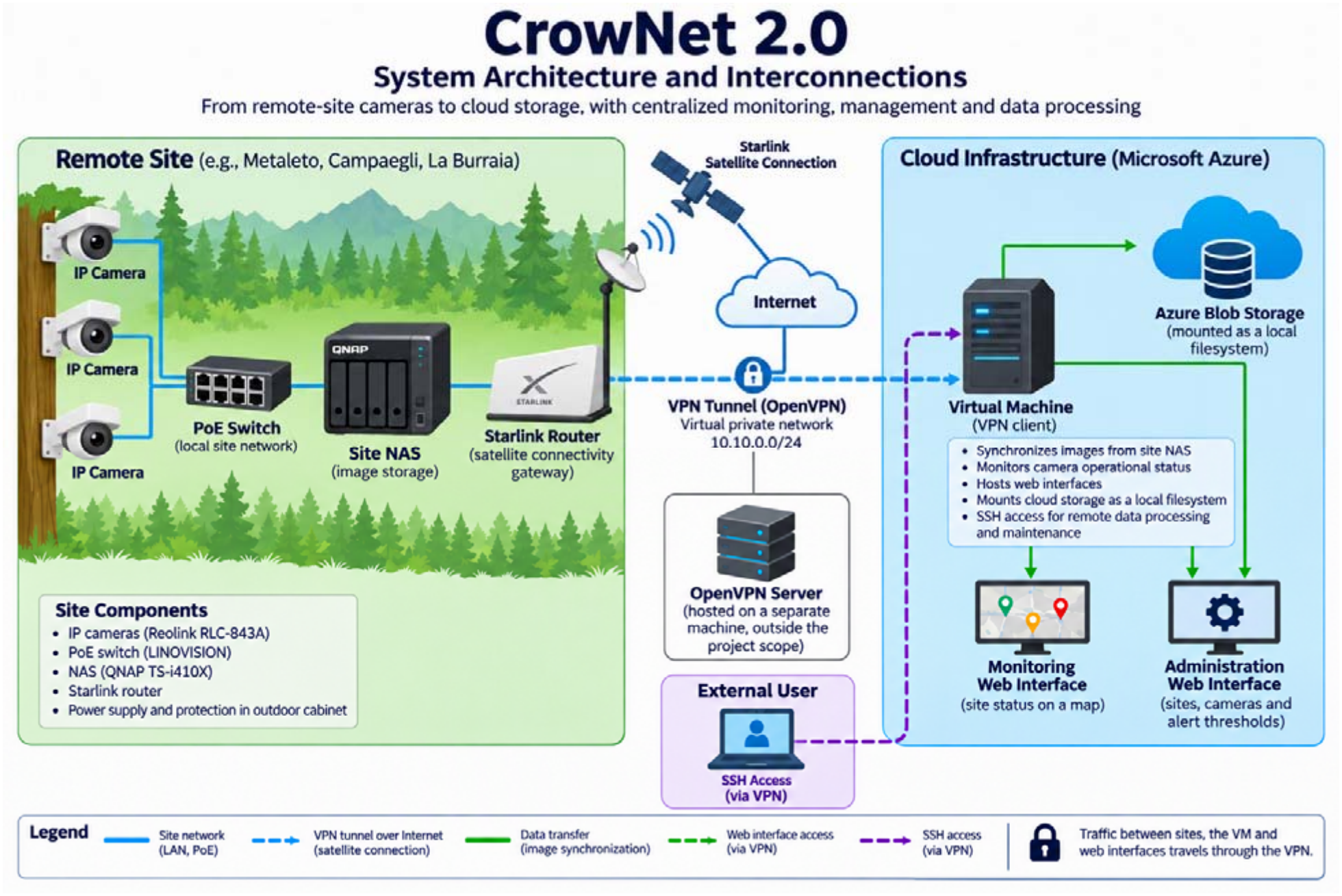
CrowNet 2.0 workflow scheme: from the remote site components to the cloud infrastructure.

Across every site, the same workflow is organized in four blocks as follows:

a. image acquisition through the devices installed on site;
b. a local network-attached storage (NAS) unit for data storage and pre-processing;
c. internet connectivity provided by a Starlink satellite terminal, enabling the NAS to maintain an always-on virtual private network (VPN) tunnel for outbound data transfer, and
d. a cloud virtual machine (VM) which receives data and interacts with the virtual private network.

Each site hosts three camera devices (Reolink RLC-843A IP webcams) mounted on tree stems with their lenses oriented towards the zenith (Figure 2). The camera is a rugged, weather- and vandal-proof security webcam, which is protected by an hemispherical transparent dome (Figure 2); it has a maximum resolution of 3840 × 2160 (8 MP) and a vertical field of view (FOV) of 55°.

**Figure 2.**
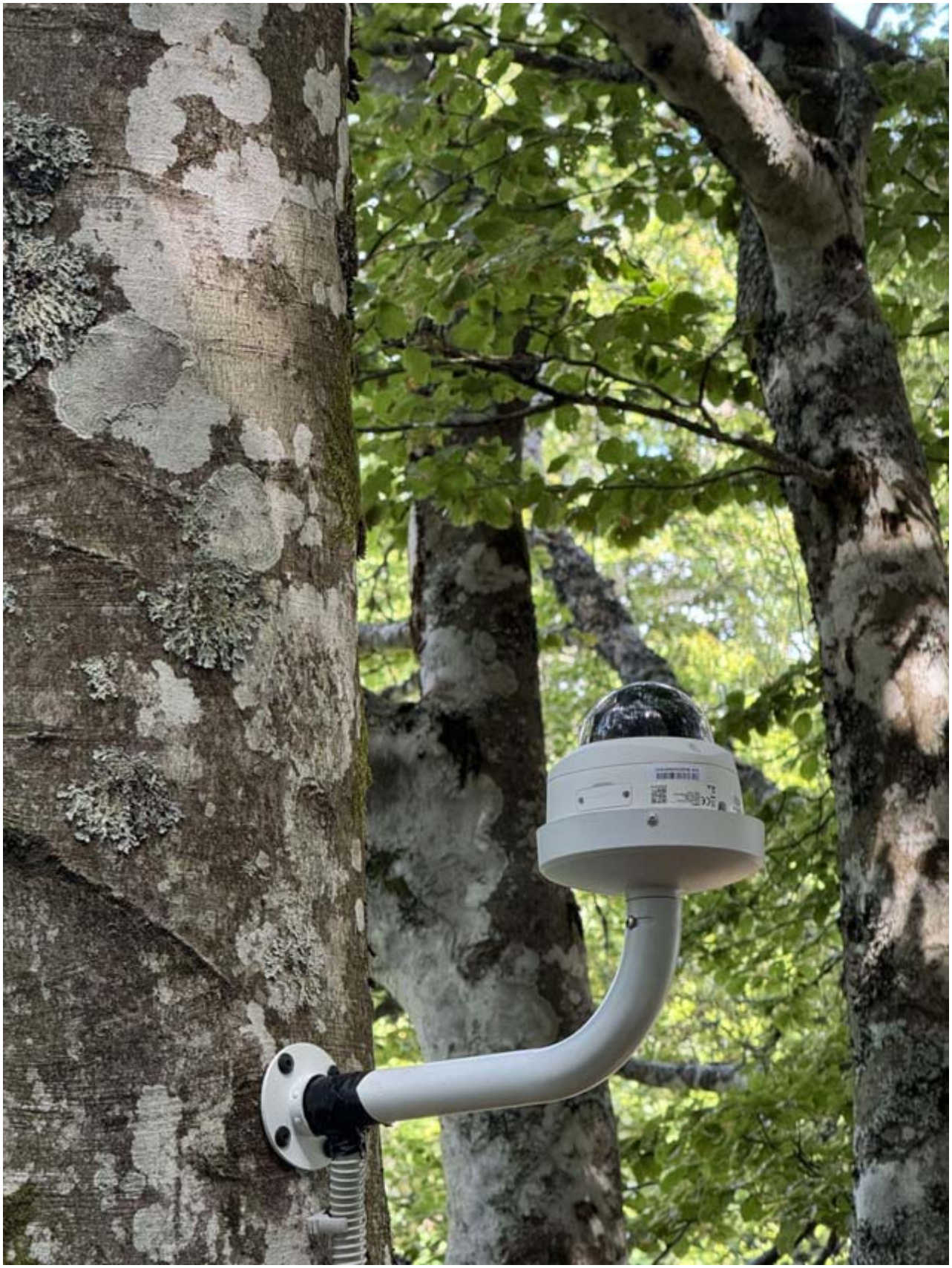
Installation of the webcam in a beech tree

Images are acquired automatically every 30’ within 6:00 – 19:00 (local) working time; images are then transferred to the local NAS through the on-site local area network. In order to prevent error in image metadata (EXIF) reading, image filename is programmed to store site, webcam ID, along with date and time of image acquisition in the name string, which can be then extracted from image processing routines. Images are stored locally (and remotely) using a site/year/month organization folders.

Using the VPN tunnel maintained by the NAS, relying on the Starlink internet connection, the NAS automatically transfers the acquired images to the cloud (Microsoft Azure) virtual machine (VM), where all the back-end processing is executed. Periodically, the virtual machine synchronizes the images to cloud object storage, which is mounted directly onto the VM as a local file system. The virtual machine hosts the R environment (R Core Team, 2026) and the coveR package (Chianucci et al., 2022), where a batch routine has been created to run scheduled batch image processing (see 2.3). The VM also hosts two distinct dasboards created for system maintenance (admin) and image processing (user). Image processing can be also performed without the dashboards by remotely accessing VM via SSH access (Figure 1).

### 2.2 Study area

Three sites were established and located in Northern and Central Apennines (Figure 3). Two sites were located within Foreste Casentinesi National Park, one in “Burraia” locality (mountainous beech (*Fagus sylvatica*) forest, altitude 1447 m a.s.l.) and one in “Metaleto” locality (isolated beech and chestnut (*Castanea sativa*) trees, altitude 886 m); another site was located in Monti Simbruini Regional Park, in “Campaegli” locality (mountainous beech forest, altitude 1430 m). Table 1 summarises the details of the sample monitoring points.

**Table 1.**
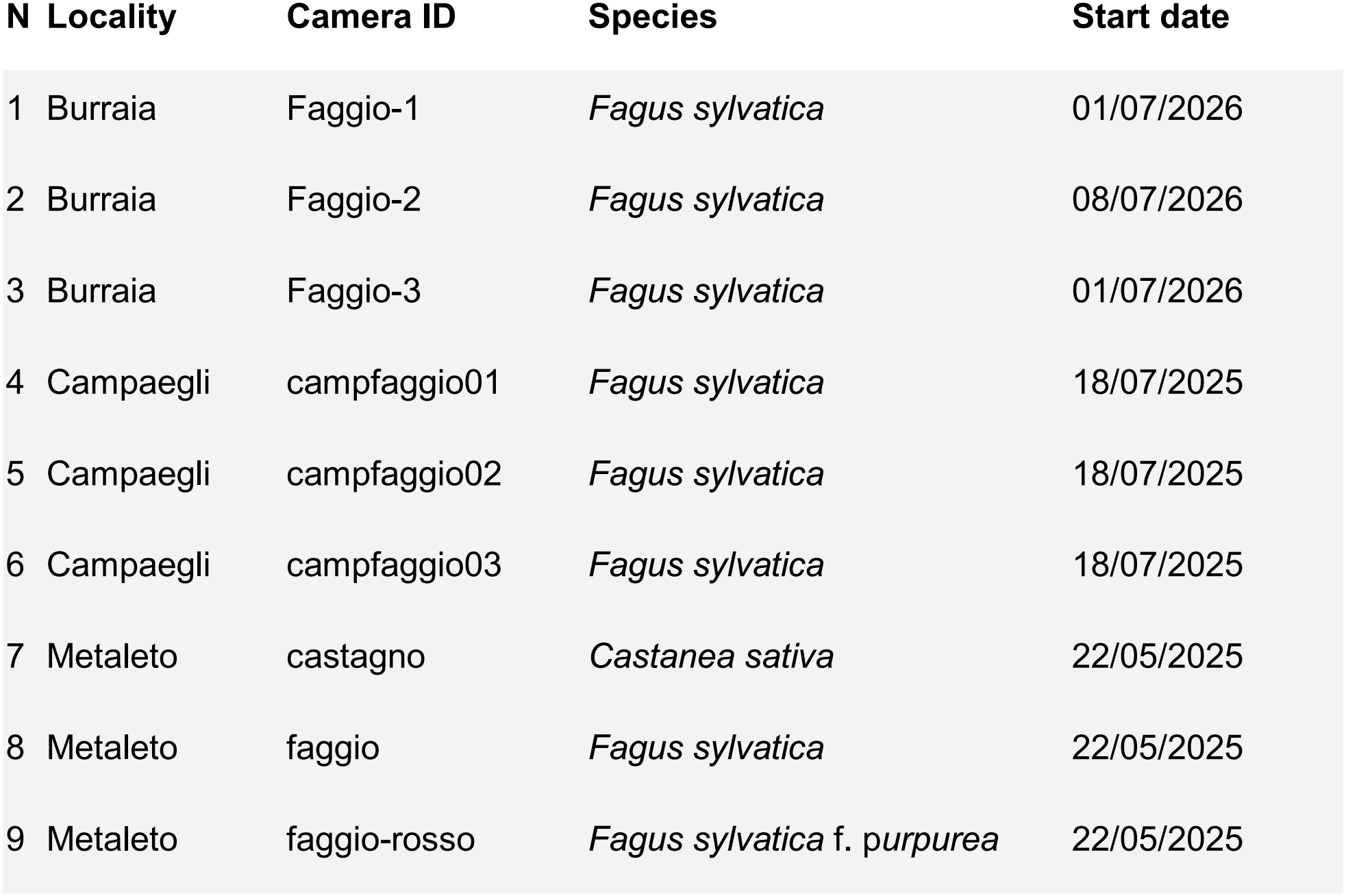
Information on the installed locality and cameras.

**Figure 3.**
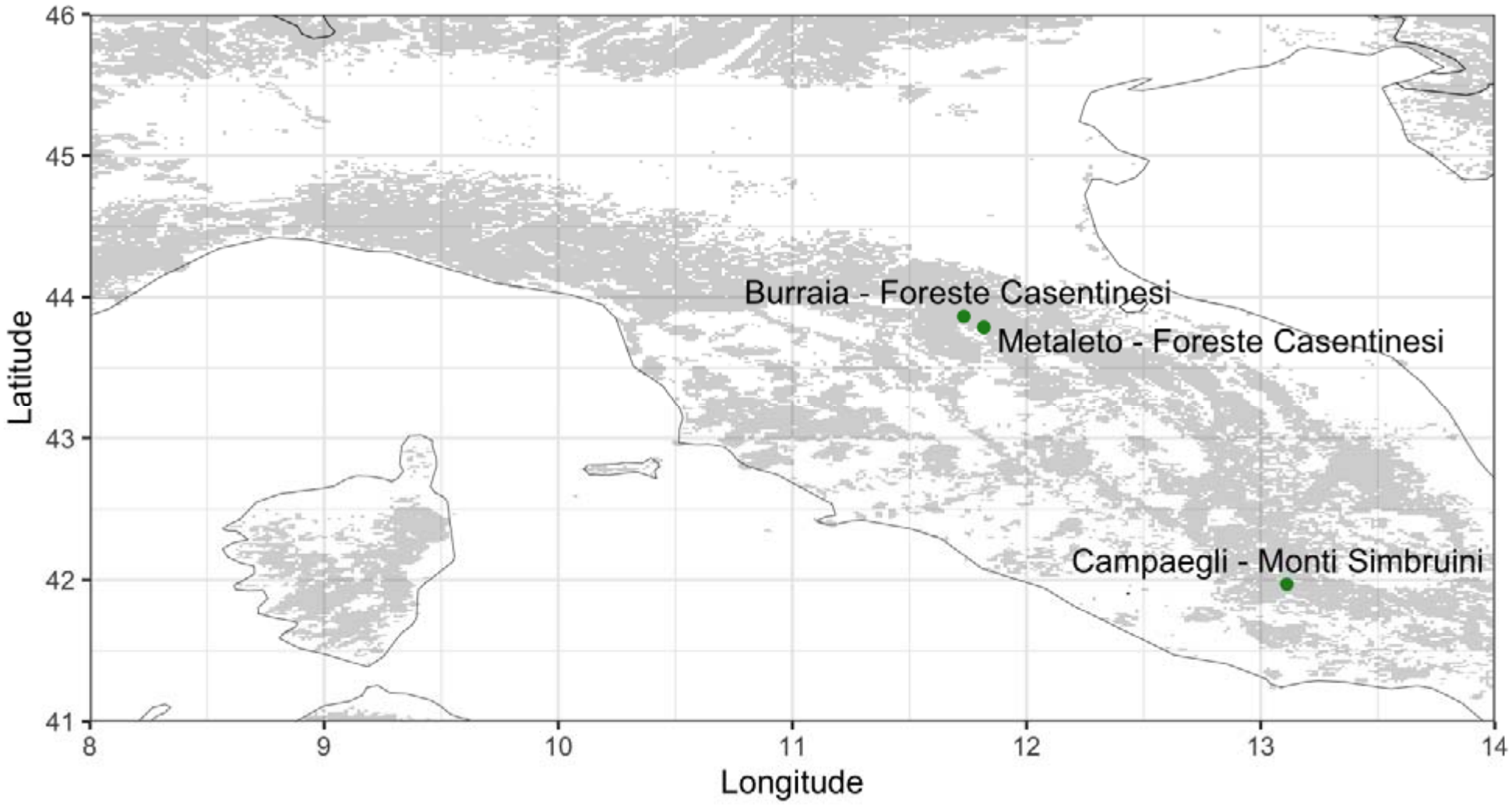
Study area. Grey areas are covered by forests with a tree cover greater than 40% according to the map of Kempeneers et al. (2011).

**Figure 4.**
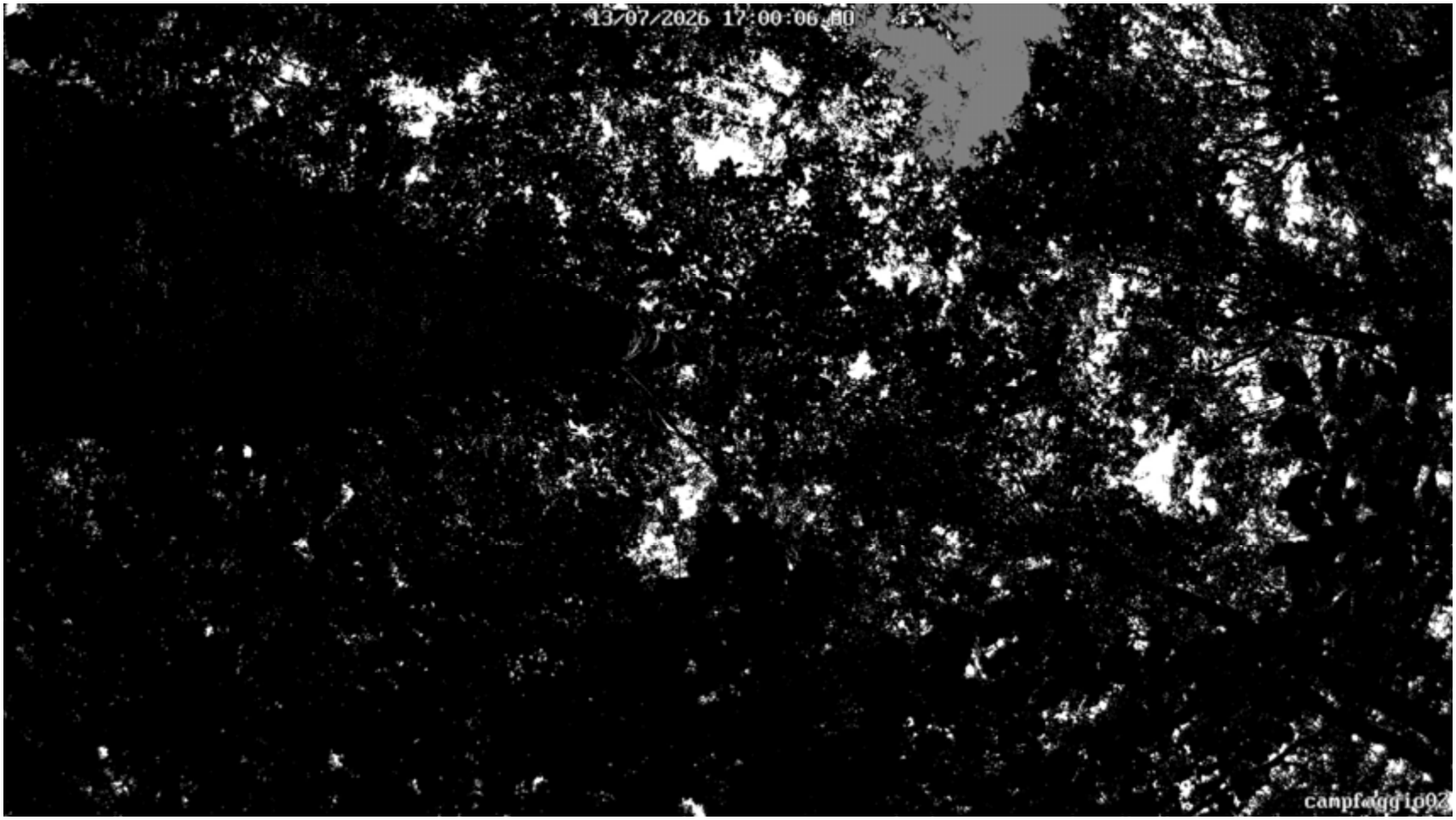
An example of a digital cover image which has been classified into canopy (black), within-crown gaps (white) and large, between-crowns gaps (grey) using coveR package (Chianucci et al., 2022). Foliage cover is the fractional complement of total gap fraction and crown cover is the fraction of canopy pixels and within-crown gaps.

### 2.3 Digital cover photography image processing and screening

Images are automatically processed via an R routine using the coveR package (Chianucci et al., 2022). At single image level, the processing procedure involves the following steps:

I. importing the blue channel of the image;
II. creating a binary image of canopy (0) and sky (1) pixels using an automatic thresholding technique (default: “Otsu” (1979) method);
III. segmenting each gap and classify it as large, between-crown gap or small, within-crown gap, based on its size (default: 1.3% of the image area; Macfarlane et al. 2007);
IV. estimate canopy (foliage: FC and crown: CC) cover and associated attributes from large and total gap fraction, using theoretical gap fraction formulas (see: Macfarlane et al. 2007; Figure 4).

In addition, the image processing assigns three quality metrics to each analysed image:

1. “FileSize”: previous studies indicate that smaller size can indicate lower quality images (Chianucci et al. 2021; Ryu et al. 2012); we set a bad-quality flag for images lower than 2/3 the mean size of each time-series (Chianucci et al. 2021; Ryu et al. 2012).
2. “blurriness”: a Laplacian variance filter is calculated from RGB images (Kraatz et al. 2025); we set the threshold to < 0.007 to indicate blurred images (Chianucci et al. 2025).
3. “BSI”: a blue sky index is calculated as (blue/red+green); we set a BSI> 0.5 to indicate bad, non-overcast sky conditions (Ryu et al. 2012).

These quality-checks are used to automatically detect bad-quality images from each (webcam) raw time series, which allows to obtain a screened time series.

The above steps are then iterated for all the images considered in the analysis session, which can be run either:

I. via the user dashboard, which allows selecting the sites, webcams, canopy attributes desired, and periods to analyse; the processing is then performed in batch;
II. manually, using a Unix/Linux terminal via SFTP, by running the script in batch using the “*screen*” functionality - this allows (multiple) terminal sessions inside a single terminal window, keeping the processing running in background, even if connection drop down. Under this option, images are analysed at (manually selected) site-year-month sessions, as the stored images are organized into site/year/month folders.

### 2.4 Example on a time-series

We illustrated the results of the continuous daily tree canopy monitoring on a webcam (`campfaggio02`) installed in a mountainous beech forest site in Monti Simbruini, Central Apennines (Figure 5). We reported results for either unscreened (raw) time series and screened time series using the three quality checks.

**Figure 5.**
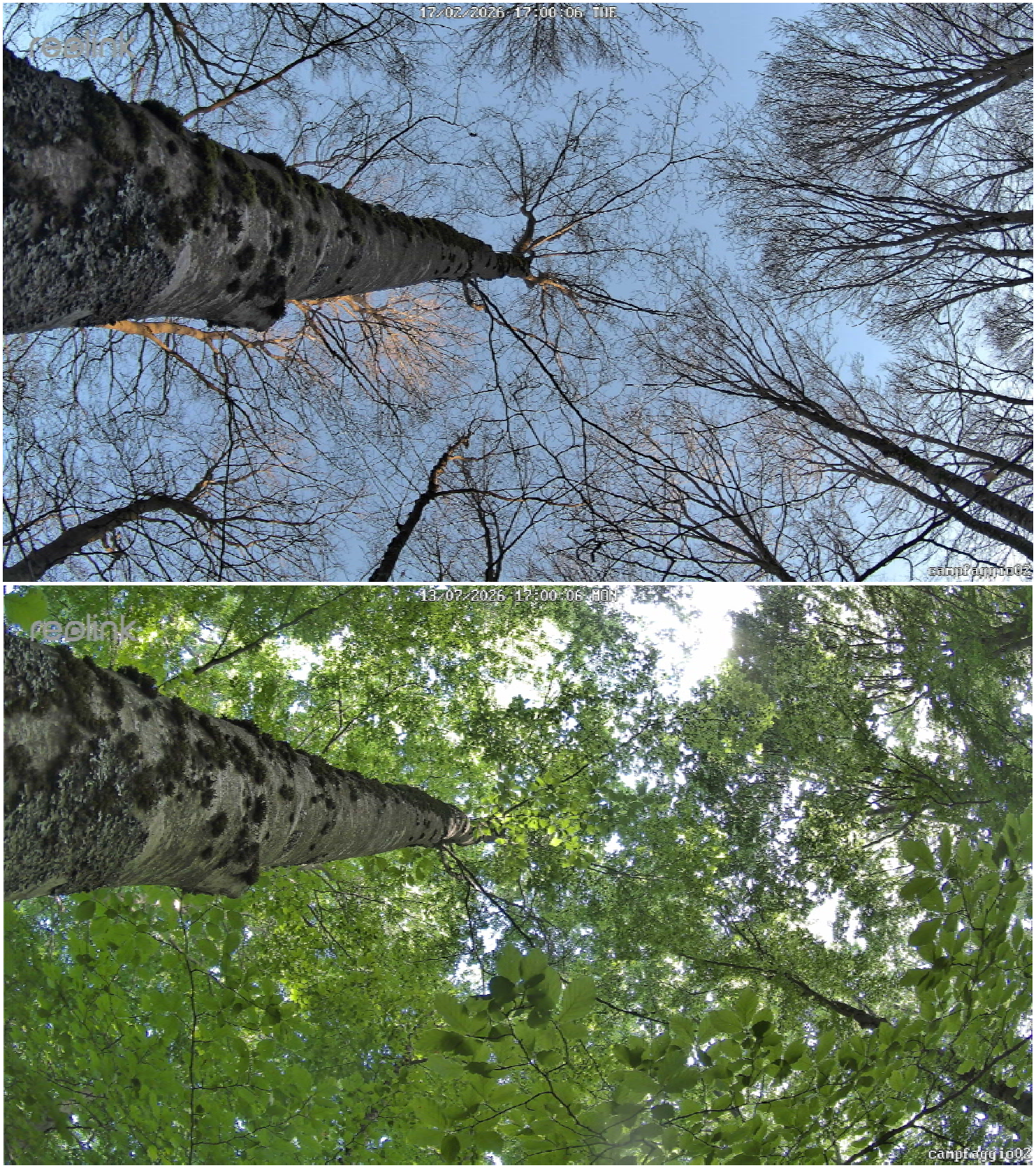
An example of two images on a webcam installed in a mountainous beech forest (webcam campfaggio02; *location:* Campaegli) at two contrasting points in the growing season.

## 3. Results

Fig. 6 illustrated the example time series gathered in the mountainous beech forest. No image acquisition failure occurred in the considered time-series. The observation period was 18/07/2025 - 30/11/2026.

**Figure 6.**
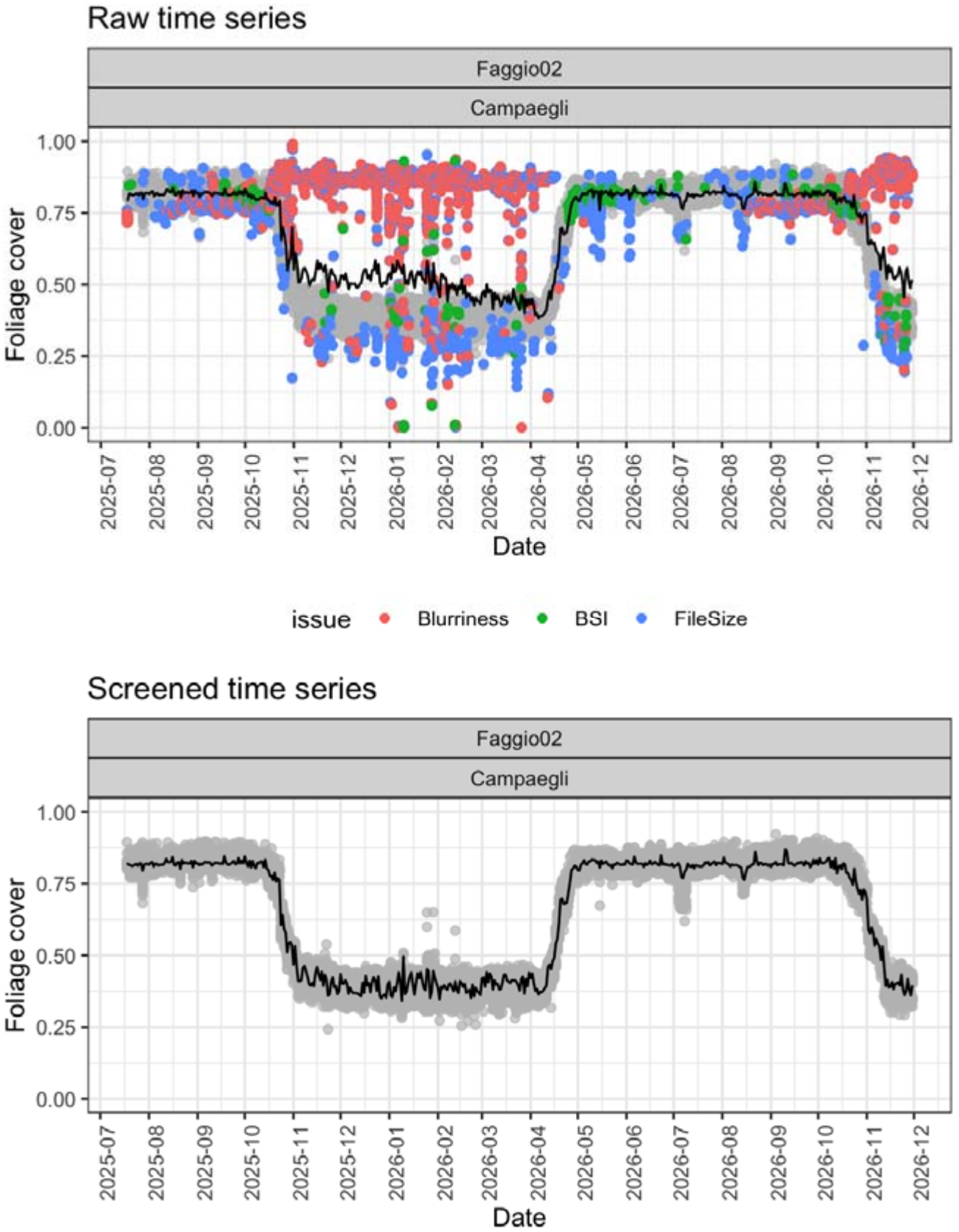
Top: Unscreened raw time series obtained from a webcam installed on a mountainous beech forest in Monti Simbruini (webcam campfaggio02; *location:* Campaegli). In the top figure, the quality-check isolated bad images based on smaller image size (blue color); blurriness (pink) and non-overcast sky (BSI; green) issues, which have been removed in the screened time series (down figure). Grey dots refer to non-issued images, while black lines refer to calculated daily mean in both time series.

In the raw time series (top), three quality-check indices (BSI, blurriness, FileSize) isolated most of the variability in the time series, with smaller file size (a result of jpg compression in bad quality images; Ryu et al. 2012) being the most frequent issue, comprising 15.5% of the images, followed by blurriness (11.8%) and non-overcast sky (BSI; 3.3 %). A total of 18.5% bad images were then disregarded using these indices (most of the bad images have more than one issue; Figure 6). Issues were more concentrated near sunrise and sunset (Figure 7).

**Figure 7.**
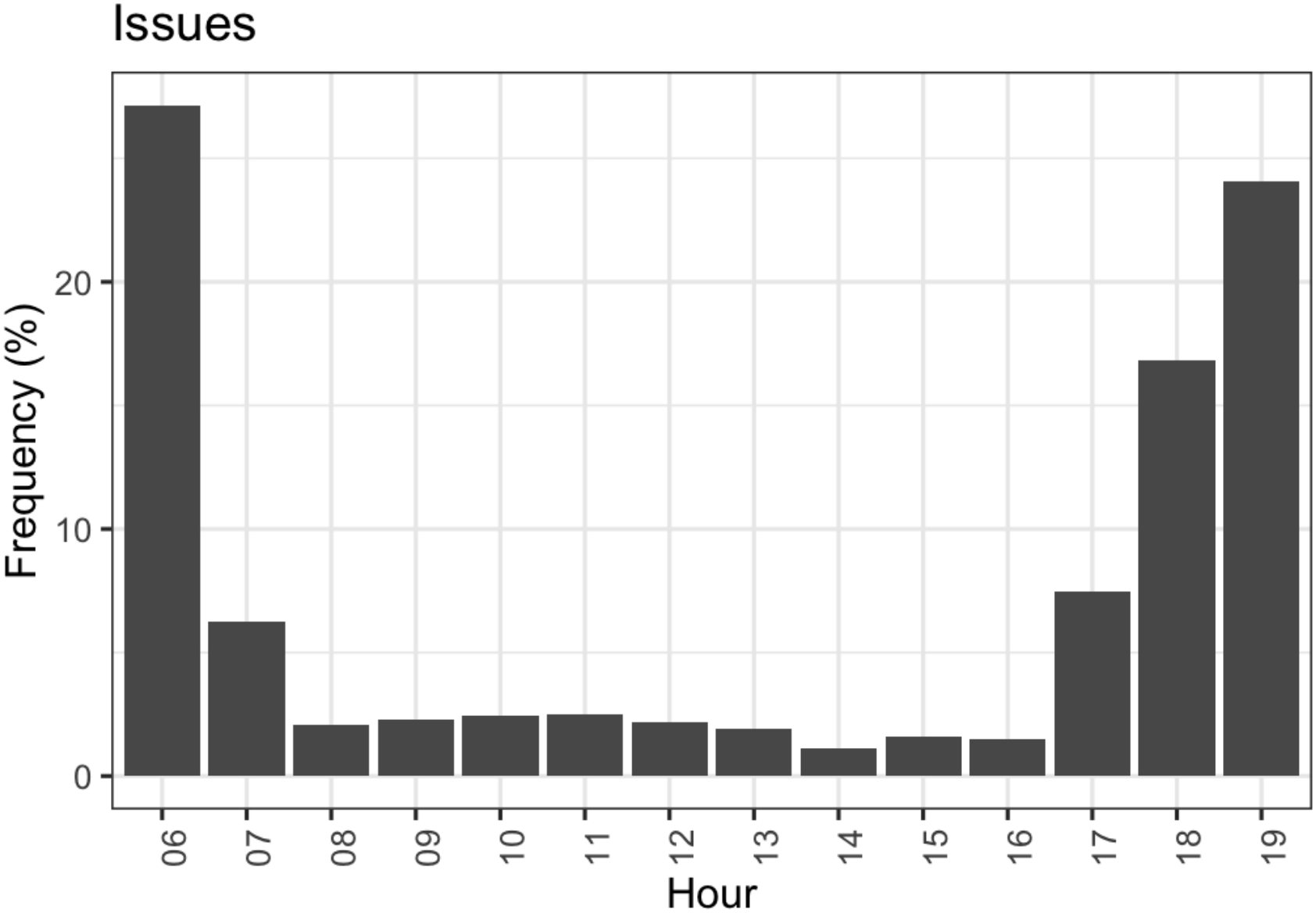
Frequency of image issues by hour in the considered example time-series (webcam campfaggio02; *location:* Campaegli).

When screening out bad quality images (down Figure 6), a smoother phenological time series can be obtained, from which the phenological transitions (start of season; SOS) and end of season; EOS) are straightforwardly derived from a fitted double logistic phenological function (Beck 2006; Figure 8).

**Figure 8.**
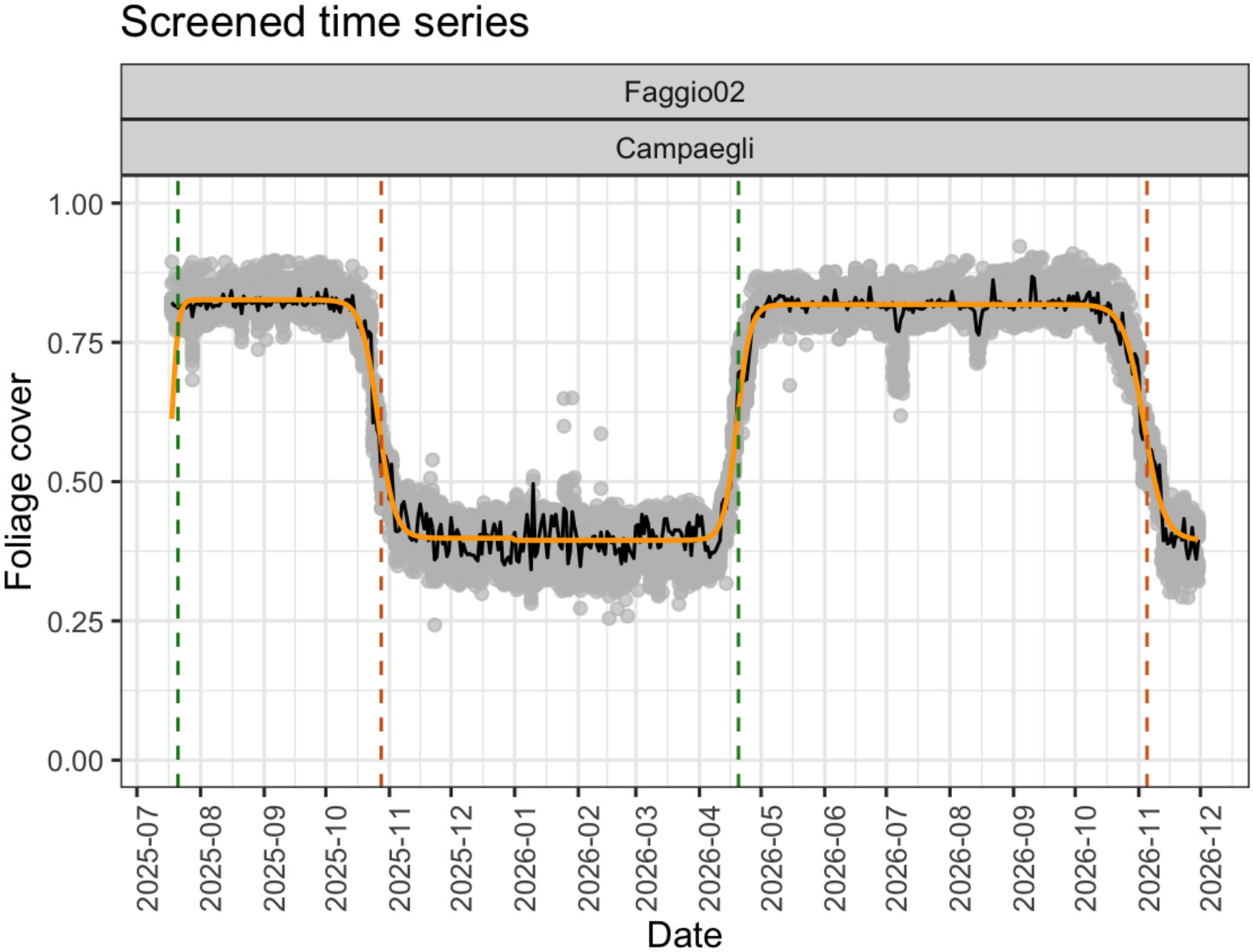
Double-logistic phenological curve (Beck 2006; orange) fitted to the screened time series (webcam campfaggio02; location: Campaegli). The vertical dashed lines indicate the onset of greenness (start of season (SOS); green) and senescence (end of season (EOS); brown), which were determined when the ascending and descending limb of the phenological curve reached the 50% seasonal amplitude (Zeng et al., 2020), respectively.

## 4. Discussion

We showed that CrowNet 2.0 provides a robust, reliable and largely automated solution, overcoming most of the previous limitations of below-canopy continuous monitoring methods, which are making these systems fully operational in field tree canopy structure and phenology monitoring. Specific improvements over the previous monitoring system (i.e., CrowNet; Chianucci et al. 2025) can be summarised as:

- Weatherproof system: previous camera-trap networks showed failures due to adverse weather, and particularly snow and raindrops, which caused camera outages (Chianucci et al. 2025; Kraatz et al. 2025). The webcams used in CrowNet 2.0 are protected by a hemispherical dome screen, which provides superior camera’s sensor protection, while easing litterfall, dust and rain flow.
- Real-time check, setup and maintenance: continuous internet transmission allows real-time remote checking of whole system functioning, either by the GUI dashboard, or by the Webcam (Reolink) proprietary smartphone APP. The GUI also allows remote maintenance and control for both acquisition, storage and processing. Temporary failure can be recovered using remote switches, while permanent failures are notified by an instantaneous alert system supporting quick user intervention.
- Remote data access, transfer and processing: Data is secured into the local storage, while a backup copy is transmitted to the remote storage. Remote data and image access is guaranteed by either a GUI dashboard or via SFTP access using the laptop terminal. Periodic image processing routines are automated in the background and allows instantaneous data, images and graphs downloading via the dashboard.
- Automation in image processing and procedures: three automated quality-checks in the coveR package allows to isolate most of the issues in the time series. While the blurriness and BSI index are performed *after* image processing, checking file size can be performed *before* image processing, allowing to filter out low size bad images in the dashboard, and further saving processing time and (in case images are removed) storage memory.

While internet connection is less of an issue in forest conditions in the proposed solution, as Starlink and its signal’s beam switching provides almost no-limiting transmission coverage, CrowNet 2.0 hinges on continuous electric power supply, which is required to ensure the whole continuous data acquisition, storage, transmission and processing workflow of the system. Based on the current configuration, the monitoring platform consumption is approximately 40W when operating without satellite connectivity and up to 140W when the Starlink terminal is continuously operating, corresponding to an average daily energy demand of approximately 3.3 kWh. Therefore, power-supply is currently the strongest requirement for operational implementation of CrowNet 2.0. While most of the long-term permanent monitoring network plots can feature continuous power supply, alternative energy deployment in off-grid conditions could be achieved using photovoltaic panels coupled with battery storage. In this case, the energy requirements may be substantially reduced by limiting Starlink operation to periodic data synchronization events, rather than maintaining a continuous satellite connection.

## Acknowledgments

We acknowledged logistic support by Reparto Carabinieri Forestali Pratovecchio (Arezzo), Parco Nazionale Foreste Casentinesi, Monte Falterona e Campigna, and Parco Naturale Regionale Monti Simbruini.

## CRediT author statement

FC: Conceptualization, Methodology, Formal Analysis, Investigation, Writing – original draft, Supervision. MG, VM, TS: Methodology, Software, Validation, Data Curation, Writing - Review & Editing. GM: Writing - Review & Editing. MP: Investigation. AC: Project administration, Funding acquisition.

## Notes

### Competing Interest Statement

The authors have declared no competing interest.

